# Effects of native eggshell membrane powder (Reggenerate®) on ageing- and hydration-related gene expression in human skin explants and on self-perceived skin condition: an *ex vivo* study and a 60-day open-label home use test

**DOI:** 10.64898/2026.12.08.770506

**Authors:** Maksym Maksymenko, Thelma Lapouge, Gérald Chêne, Vincent Cremonese, Marion de Lantivy, Samuel Olivier, Xincheng Liu

## Abstract

Eggshell membrane (ESM) is a bioactive matrix of interest for skin health. This study combined a 60-day Home Use Test (HUT) and an exploratory *ex vivo* study to investigate native ESM powder (Reggenerate®). In the HUT, 68 women aged 40–70 took 300 mg/day and completed self-assessments at D0, D30 and D60. Participants reported improvements in perceived skin quality, radiance, texture, firmness, elasticity and hydration. Mean facial skin discomfort decreased from 5.73 at baseline to 1.20 at D30 (−79%) and 1.74 at D60 (−70%) (p < 0.05).

For the *ex vivo* study, human skin explants from one young (30 years) and one older (55 years) donor were exposed to ESM at 0.05, 0.5 and 5 g/L for 24 h. The expression of 18 genes was assessed by RT-qPCR. ESM was not cytotoxic at the tested concentrations. AQP1 and SIRT6 expression increased at 0.05 g/L, whereas HAS2 expression decreased at 0.5 g/L. No consistent dose-response relationship was observed.

These findings suggest promising self-perceived improvements in skin health, supported by preliminary changes in gene expression. Further studies involving larger populations and complementary molecular and instrumental assessments would further strengthen these findings and further substantiate the benefits of Reggenerate® on skin health.

## 1. Introduction

Skin aging is a multifactorial process resulting from the interaction between intrinsic factors (chronological age, cellular senescence) and extrinsic factors (UV radiation exposure, environmental pollution) that lead to structural and functional modifications of the skin. The dermis, rich in fibroblasts and extracellular matrix (ECM) components, is particularly affected during aging, with a progressive decrease in the expression of genes encoding key constituents such as type I and III collagens and elastin fibers, contributing to the loss of skin firmness and elasticity [1].

At the molecular level, these alterations are associated with an imbalance between extracellular matrix synthesis and degradation, with upregulation of matrix metalloproteinases (MMPs) and reduced stimuli for collagen and hyaluronic acid synthesis [2, 3]. Increased activity of MMP-1, MMP-3 and MMP-9 is associated with accelerated fragmentation of collagen fibers and progressive alteration of the dermal structure. This activity is normally counterbalanced by tissue inhibitors of metalloproteinases (TIMPs), in particular TIMP-1, which forms 1:1 inhibitory complexes with most MMPs; during ageing, the MMP/TIMP balance shifts towards matrix degradation, as TIMP expression no longer compensates for increased MMP activity [4].

In parallel, skin hydration depends on the synthesis and maintenance of glycosaminoglycans such as hyaluronic acid, regulated by the enzymes HAS1 and HAS2, and on the transport of water and glycerol via aquaporins such as AQP3 [5–7]. During aging, these physiological mechanisms change, contributing to a reduced water retention capacity and increased skin dryness [8]. Among other biological factors involved are increased oxidative stress, accumulation of senescent fibroblasts, and disruption of signaling pathways (MAPK, NF-κB), which negatively influence the synthesis of essential structural proteins [9, 10].

The inner eggshell membrane (ESM) is a biological matrix rich in bioactive peptides, dermal constituent proteins, and glycosaminoglycans. Several preclinical and clinical studies have suggested that ESM-derived preparations may interact with molecular pathways relevant to skin health, by modulating gene expression and promoting the synthesis of extracellular matrix components (collagens, elastin) or by modulating pathways related to keratinocyte differentiation [11–13].

Previous studies have demonstrated that eggshell membrane-derived extracts are capable of modulating biological pathways involved in skin aging and inducing measurable tissue improvements. For example, topical application of a solubilized eggshell membrane extract reduced the wrinkle area ratio from 23.11 ± 1.41% to 17.55 ± 1.21% after 2 weeks, as reported in a pilot clinical study [14]. *In vitro* studies using human dermal fibroblasts have further shown that exposure to hydrolyzed ESM resulted in more than two-fold higher expression of type III collagen, matrix metalloproteinase-2 and decorin mRNAs under the tested conditions [15]. Other studies combining *in vitro* approaches and animal models have highlighted the effect of ESM preparations on keratinocyte differentiation, hyaluronic acid synthesis, and signaling pathways related to skin aging. In particular, treatment with 1 mg/mL enzymatically hydrolyzed ESM (eESM) increased the expression of keratinocyte differentiation markers in human keratinocytes, while dietary supplementation with 8% powdered ESM (pESM) increased the expression of several growth factors and suppressed skin thinning in IL-10 knockout mice [12]. Finally, histological analyses showed a significant increase in type III collagen fibers in the papillary dermis following S-ESM treatment [14].

Preclinical and clinical studies further suggest that eggshell membrane fractions can be assimilated after ingestion and exert systemic effects. In rodents, digestibility and metabolism studies show that a large portion of both non-hydrolyzed and hydrolyzed eggshell membrane proteins is absorbed and utilized by the organism, indicating good bioavailability and NPU (Net Protein Utilization) (digestibility: 87.0% and 94.8%, respectively, for non-hydrolyzed and hydrolyzed ESM proteins, compared with 98.5% for casein; NPU: 84.7% and 84.6%, respectively, compared with 75.1% for casein)[16]. Animal models have demonstrated that dietary supplementation with ESM modulates cutaneous tissue and inflammatory markers (e.g., modulation of growth factors and prevention of skin thinning in IL-10 KO mice), illustrating a possible functional translation *in vivo* [12]. In humans, trials involving eggshell membrane hydrolysates or commercial preparations have reported beneficial effects following oral administration, notably improvements in skin appearance and clinical outcomes for joint-related indications, supporting the concept of potential systemic action after supplementation [17]. Finally, expert opinions and safety evaluations (EFSA) on eggshell membrane hydrolysate confirm that at usual doses (e.g., ∼450 mg/day) the product can be considered safe as a food/supplement, which facilitates its use in oral administration trials [18].

The present work extends these observations by combining two complementary approaches. Firstly, an open-label home use test (HUT) in 68 women aged 40–70 years assessed self-perceived skin changes and tolerability after 60 days of oral supplementation with 300 mg/day. Secondly, an exploratory *ex vivo* study in human skin explants, a model closer to native skin than cell monolayers, was used to screen the effect of native ESM powder on 18 genes related to the extracellular matrix, hyaluronic acid synthesis, hydration and ageing. The objective was to evaluate whether ESM modulates skin genes related to ageing and hydration, and whether these observations are consistent with the benefits perceived by users under real-life conditions, in order to inform the design of future placebo-controlled trials.

## 2. Materials and methods

### 2.1. Consumer study – Home Use Test (HUT)

#### 2.1.1. Population, recruitment, and procedure

Sixty-eight (68) women aged 40 to 70 years were recruited for this monocentric Home Use Test. Participants were selected based on self-reported signs of skin aging (lack of radiance, loss of elasticity and/or firmness) and after verification of exclusion criteria (pregnancy/breastfeeding, known allergy to egg-based products, simultaneous participation in another study, absence of wash-out period when applicable, etc.). The protocol required taking one capsule per day for 60 days, with self-assessments at D0, D30, and D60 via online questionnaires. Each participant served as her own control (D0 baseline); no placebo group was included. Of the 68 women enrolled, 68 completed the D30 questionnaire and 68 the D60 questionnaire; 0 withdrew. Instructions (procedures to follow, restrictions, support modalities) and the evaluation schedule were provided to participants before the start.

Each capsule contained 300 mg of Reggenerate® eggshell membrane powder (Circul’Egg, France), with no added excipient.

#### 2.1.2. Inclusion/exclusion criteria

The criteria applied included:

- Inclusion: women aged 40–70 years, self-reported early signs of skin aging (lack of radiance/elasticity/firmness).
- Exclusion: pregnancy/breastfeeding, vegan individuals or those refusing egg-based products, known allergies/intolerances to a product ingredient, simultaneous participation in a similar study, recent or current use of supplements targeting elasticity/firmness/radiance that was not discontinued (wash-out required), professionals in the sector (marketing, studies), etc.

#### 2.1.3. Administration procedures and instructions

Participants received an instruction sheet and the study product. The dosage was 1 capsule per day, preferably in the morning on an empty stomach, for 60 days. Participants committed to not modifying their dietary habits, physical activity, or facial skincare routine during the test duration, to not use other targeted supplements, and to comply with product storage conditions (out of reach of children, temperature ≤ 25°C). The instructions and evaluation schedule (D0, D30, D60) were included in the instruction sheet distributed to the panel.

#### 2.1.4. Evaluation procedure and schedule

Participants completed three online questionnaires: at D0 (before first intake), D30 (after 1 month), and D60 (end of treatment, 2 months). The questionnaires were sent via automated email through the survey platform (Redjade link) and could be completed on computer, tablet, or smartphone. A support service (telephone and email) was available for any questions related to product use or questionnaire completion.

#### 2.1.5. Criteria for evaluating perceived effectiveness

All efficacy evaluations reported in this study are self-assessments performed by participants via structured questionnaires. The primary endpoints included subjective items on firmness, elasticity, radiance, hydration, skin discomfort sensation (Visual Analog Scale, VAS, 0-10), overall satisfaction, as well as purchase and recommendation intentions. This approach is consistent with the objective of a HUT focused on user perception and acceptability under real-world usage conditions.

#### 2.1.6. Tolerability and safety

The instructions required reporting of any adverse effects via the contacts provided (telephone/email). No serious adverse events requiring study discontinuation were reported according to the HUT report; compliance with the dose (adherence) and the absence of major problems were documented.

#### 2.1.7. Regulatory compliance and standards followed

The consumer study was conducted in compliance with ethical and regulatory rules applicable to consumer evaluations and data protection. More specifically, the following good practices were followed or taken into consideration during the design and conduct of the HUT:

- GDPR — protection and processing of participants’ personal data; informed consent and confidentiality of responses.
- ISO 9001 — quality management system applicable to the service provider’s operational processes.
- ISO 11136 — guidelines for hedonic testing and sensory studies conducted with consumer panels (methodology and questionnaire validation).
- Professional ethical charters — ethical and methodological principles from the recommendations of SFAS (French Society of Food Sciences) as well as ICC/ESOMAR codes for market research and consumer surveys.

These standards and charters govern the collection, processing, and reporting of consumer data and aim to ensure methodological quality, transparency, and participant protection (consent, anonymization, data security).

#### 2.1.8. Data analysis

Analyses were performed on participants who completed each visit (D30: n = 68; D60: n = 68). Quantitative variables were expressed as mean ± standard deviation and compared between time points (D0, D30, and D60) using repeated-measures ANOVA followed by Duncan’s test for multiple comparisons. For qualitative variables, comparisons between two modalities were performed using McNemar’s test, while comparisons involving more than two modalities were performed using the Cochran–Mantel–Haenszel (CMH) test. For items rated on 0–10 scales, agreement was defined as scores 7–10 and disagreement as scores 0–3. Statistical significance was assessed at the 95% confidence level (*p* < 0.05), and statistically significant differences are indicated by an asterisk (*).

### 2.2. Ex vivo study – Mechanistic analysis

#### 2.2.1. Origin of ESM, explants, donors, and replicates

The test material was Reggenerate® (Circul’Egg, Janzé, France), a native eggshell membrane powder obtained from hen eggshells collected from the egg-processing industry. About 2% of the powder is soluble in aqueous medium at pH 7.

The explants were provided by Genoskin (France). The explants were obtained from 2 adult human donors (females): a “young” donor aged 30 years (Fitzpatrick type 2) and an “older” donor aged 55 years (Fitzpatrick type 3). Batch certificates and donor information (age, absence of skin pathology, virological status) are included in the file.

The protocol required n = 3 explants per donor (3 biological replicates) per condition. However, for the young donor, one explant was excluded as an outlier (aberrant value), so the results are presented for n = 2 for the donor ≤ 30 years and n = 3 for the donor ≥ 50 years.

#### 2.2.2. Growing conditions and method of application of the compound

The skin explants were cultured at 37°C in a humidified atmosphere containing 5% CO_2_, using the proprietary culture medium developed by Genoskin. The tissues were maintained in culture at the air-liquid interface, a configuration in which the basal surface of the explant is in contact with the culture medium while the epidermal surface remains exposed to air.

ESM powder was suspended directly in the culture medium, so that the explants were exposed through their dermal (basal) side. Because native ESM is largely insoluble (about 2% soluble at pH 7), the tissue was mainly exposed to the soluble fraction and to fine particles released into the medium. This set-up does not reproduce the digestion products that reach the skin after oral intake; it was therefore used as an exploratory screening model rather than as a simulation of systemic exposure.

Three final concentrations were evaluated in the culture medium: 5 g·L^−1^, 0.5 g·L^−1^, and 0.05 g·L^−1^, corresponding to a series of successive decimal dilutions. These three doses were selected for the final experimentation after verifying the absence of cytotoxicity. After 5 days of stabilization in culture, the medium was replaced, and the explants were exposed to the added compounds at the indicated doses for 24 hours before sampling.

#### 2.2.3. Verification of non-cytotoxicity (pre-test)

The cytotoxicity assay was performed upstream on explants (Alamar Blue/Resazurin procedure). The explants were exposed to the same concentrations (5; 0.5; 0.05 g·L^−1^); during the last 2 hours, the explant was removed from the gel and placed in a plate containing Alamar Blue; the conversion of resazurin to resorufin was measured by spectrofluorimetry (Tecan Infinite® F500, Thermo Fisher Scientific, USA) in the supernatant to estimate viability.

#### 2.2.4. RNA extraction, cDNA synthesis, and RT-qPCR—analytical method

The explants were lysed and homogenized using lysis reagent (QIAzol®, QIAGEN Group, USA) with a homogenizer (The Precellys® Evolution Touch). The lysate was then mixed with chloroform and centrifuged at 4,000 × g to separate the phases. The supernatant was recovered and subjected to column purification according to the GeneJET RNA Purification kit protocol, including the addition of 70% ethanol and washing steps. The purified RNA was eluted in water.

Reverse transcription was performed from 1 µg of total RNA using the Maxima First Strand Synthesis Kit, according to the manufacturer’s instructions. Quantification of gene expression was performed by RT-qPCR using the ΔΔCt method. Calculations were performed as follows:

ΔCt(gene of interest) = Ct(sample) − Ct(vehicle);

ΔCt(housekeeping gene) = Ct(sample) − Ct(vehicle);

ΔΔCt = ΔCt(housekeeping gene) − ΔCt(gene of interest);

Relative expression was calculated according to the formula 2^ΔΔCt, expressed as fold induction relative to the aged control ≥ 50 years. Genes with Ct > 30 in control explants or with non-specific melting curves were considered non-quantifiable and excluded from the analysis.

#### 2.2.5. Selection of genes of interest

The analyzed genes were selected based on their recognized involvement in dermal structure, skin hydration, skin aging, and extracellular matrix remodeling. The gene categories studied are presented below:

1. Extracellular matrix genes (dermal structure, matrix remodeling and degradation (10 genes): COL1A1; COL3A1; COL4A1; FN1; HAS1; HAS2; HAS3; MMP1; MMP3; TIMP1.
2. Genes involved in skin hydration (6 genes): AQP1; AQP3; CD44; CDH1; CLDN1; TJP1 (ZO-1).
3. Genes involved in inflammation and aging (2 genes): IL10; SIRT6.

#### 2.2.6. Statistical analysis

Data are expressed as mean ± SEM, with n = 3 explants for the aged control (≥ 50 years) and for each treated condition, and n = 2 explants for the young control (≤ 30 years). Gene expression was quantified using the ΔΔCt method and expressed as fold induction relative to the aged control (≥ 50 years). For each gene, statistical comparisons were performed using a Student’s *t*-test. The young control was compared with the aged control, and each treated condition was compared with the aged control. A total of 18 genes were analyzed at three concentrations of Reggenerate®. The significance threshold was set at *p* < 0.05.

## 3. Results

### 3.1. Results of the consumer study (HUT)

#### 3.1.1. Overall satisfaction and speed of action

The overall satisfaction of participants is high: 87% after 1 month and 85% after 2 months report a positive perception of the product following the trial period. After 2 months of treatment, 31% of consumers are “completely satisfied” with the product, this percentage being significantly higher (at 95%) compared to that observed after 1 month (% “completely satisfied” = 15% after 1 month). The perception of speed of action is also favorable, with 78% of participants reporting effects as early as the first month. These perceptions are quantitatively documented in Figure 1, which illustrate the distribution of overall satisfaction at D30/D60 and the proportion of participants reporting perceived speed of action.

**Figure 1.**
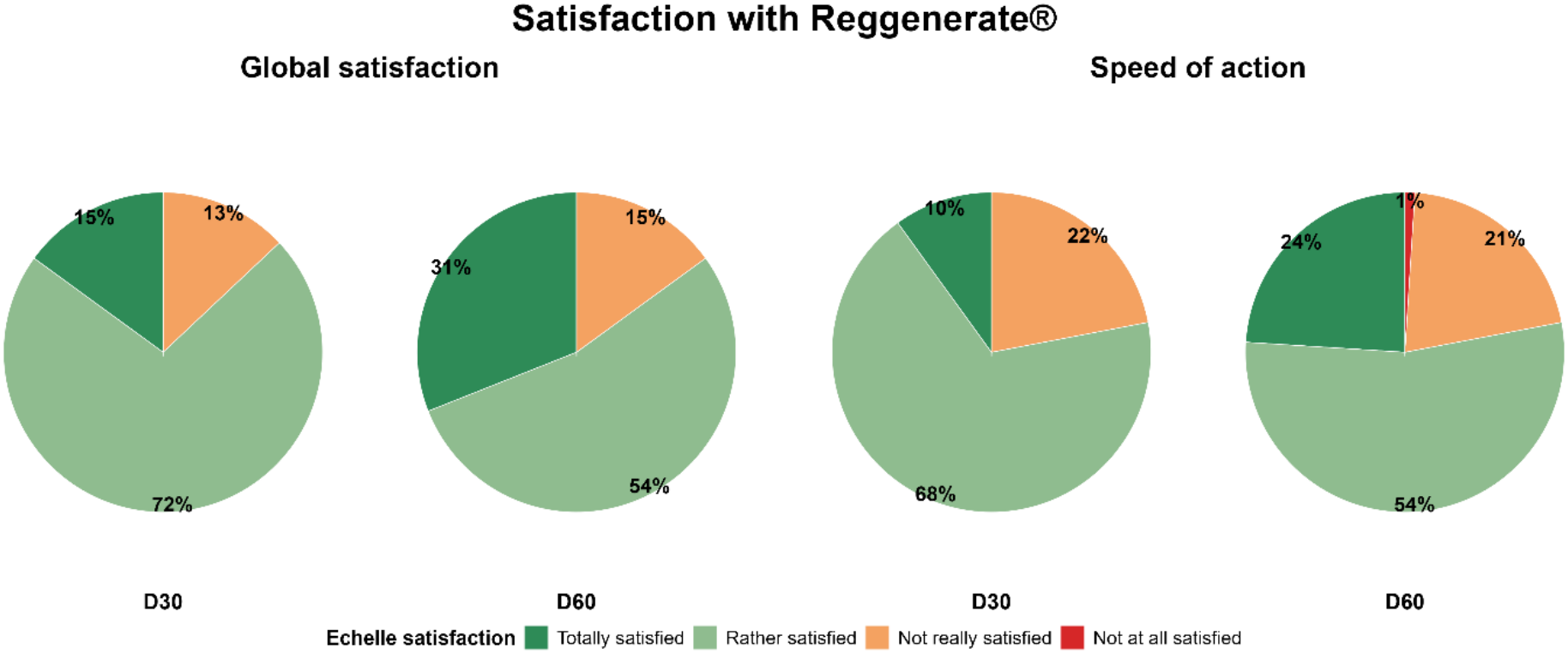
Overall satisfaction and perceived speed of action following supplementation with Reggenerate®. Overall satisfaction and perceived speed of action were assessed after 30 days (D30) and 60 days (D60) of daily supplementation. Results are expressed as percentages of participants in each response category.

#### 3.1.2. Perceived benefits — overall improvement and radiance

The 78% of participants reported perceived improvements in overall skin quality, which are generally reinforced at D60 (31% of consumers agree that “Yes, really, I notice a general improvement in the quality of my facial skin,” and this percentage is significantly higher (at 95%) compared to the percentage observed after 1 month (% “Yes, really” = 13% after 1 month)), and 76% notice an improvement in their skin radiance as early as D30. The temporal evolution of these items is summarized in Figure 2; these graphs confirm that most participants observe an improvement in radiance and overall facial appearance after 1–2 months of supplementation.

**Figure 2.**
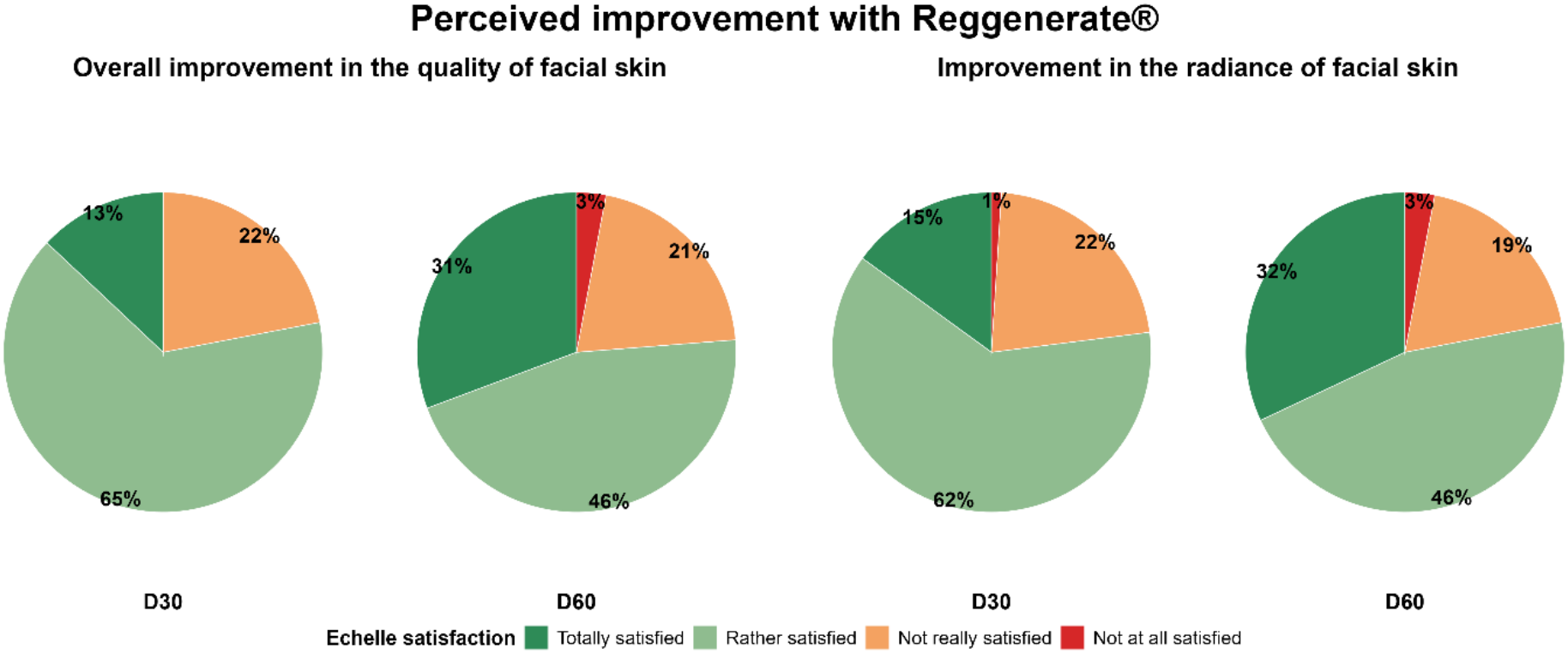
Self-perceived improvements in overall facial skin quality and radiance following supplementation with Reggenerate®. Participants’ perceptions of changes in overall facial skin quality and skin radiance were assessed after 30 days (D30) and 60 days (D60) of daily supplementation. Results are expressed as percentages of participants in each response category.

#### 3.1.3. Visual analog scale (VAS) — overall discomfort intensity

The visual analog scale (VAS) used to measure the intensity of skin discomfort shows a marked decrease: the mean drops from a high level (5.73/10) at baseline to a very low value (1.2/10) at D30, with a slight increase (1.74/10) at D60 but remaining largely below the initial value. The intensity of overall facial skin discomfort remains stable between D30 and D60 (no statistical difference between D30 and D60). In relative terms, the observed mean reduction in VAS is approximately −70% to −79% versus D0, which reflects a clear subjective improvement (at 95%) in skin comfort (Figure 3).

**Figure 3.**
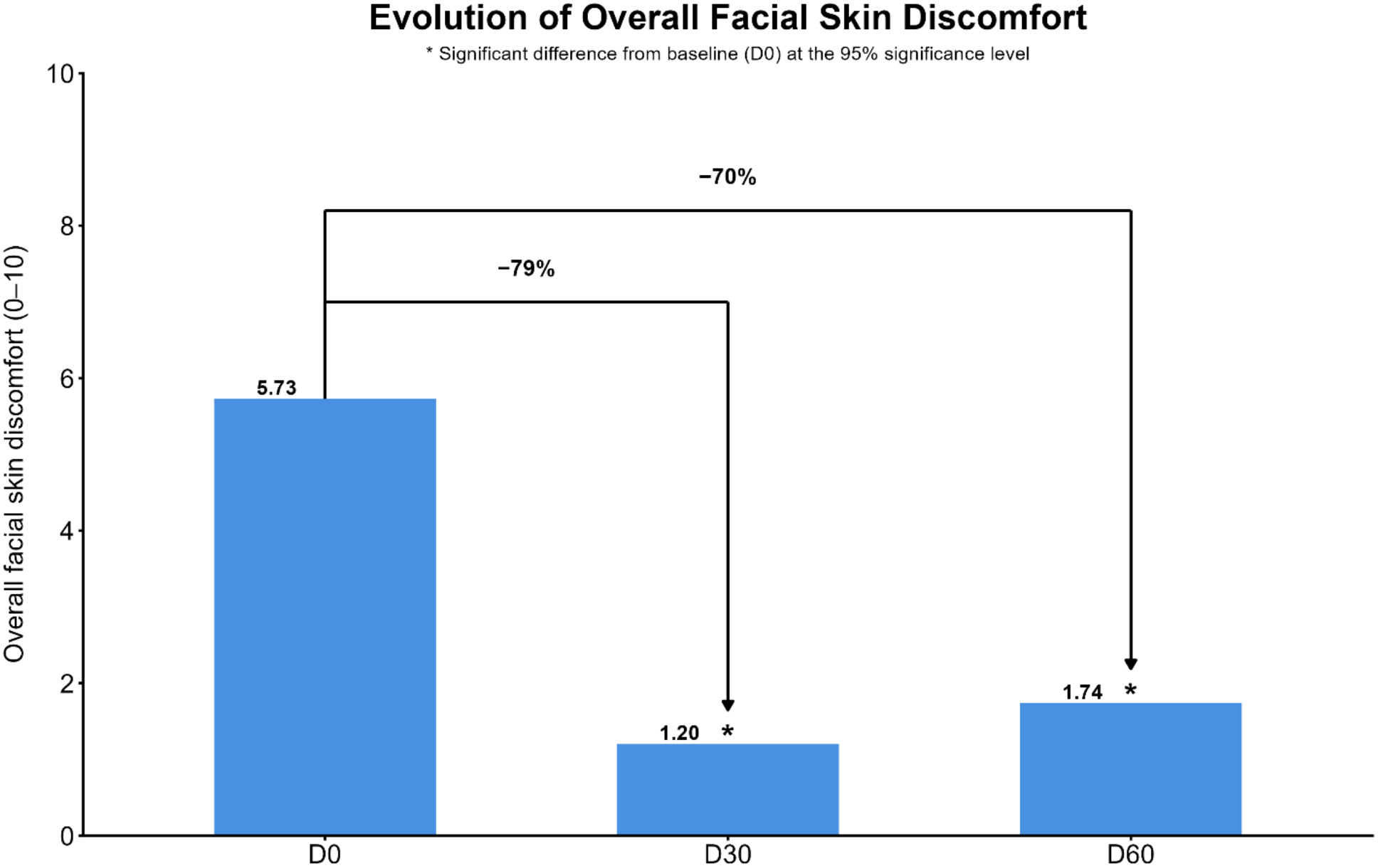
Evolution of self-reported facial skin discomfort during the 60-day Home Use Test (HUT). Overall facial skin discomfort was assessed using a visual analog scale (VAS; 0–10) at baseline (D0), after 30 days (D30), and after 60 days (D60) of daily Reggenerate® supplementation. Values are expressed as mean scores. Percentages above the brackets indicate the relative reduction in mean discomfort compared with baseline. An asterisk (*) indicates a statistically significant difference compared with D0 (p < 0.05).

#### 3.1.4. Changes in skin condition — multiple items

##### 3.1.4.1. Skin texture and appearance

Several improvements were observed in skin texture and appearance during the study. The proportion of positive responses for skin softness increased from 27% at D0 to 76% at D30 and 71% at D60. Similarly, positive responses for skin smoothness increased from 12% at D0 to 52% at D30 and 51% at D60. For skin suppleness, positive responses increased from 23% at D0 to 60% at D30 and 61% at D60. These changes were statistically significant compared with D0 at both D30 and D60 (p < 0.05), with no significant difference between D30 and D60.

For the negatively worded item “Does your skin lack radiance?”, the proportion of participants answering “Agree” decreased from 92% at D0 to 13% at D30 and 21% at D60. This decrease was statistically significant compared with D0 at both D30 and D60 (p < 0.05). In contrast, the proportion of participants agreeing that their skin was shiny remained similar over time (17% at D0, 16% at D30 and 13% at D60), with no statistically significant difference.

**Figure 4.**
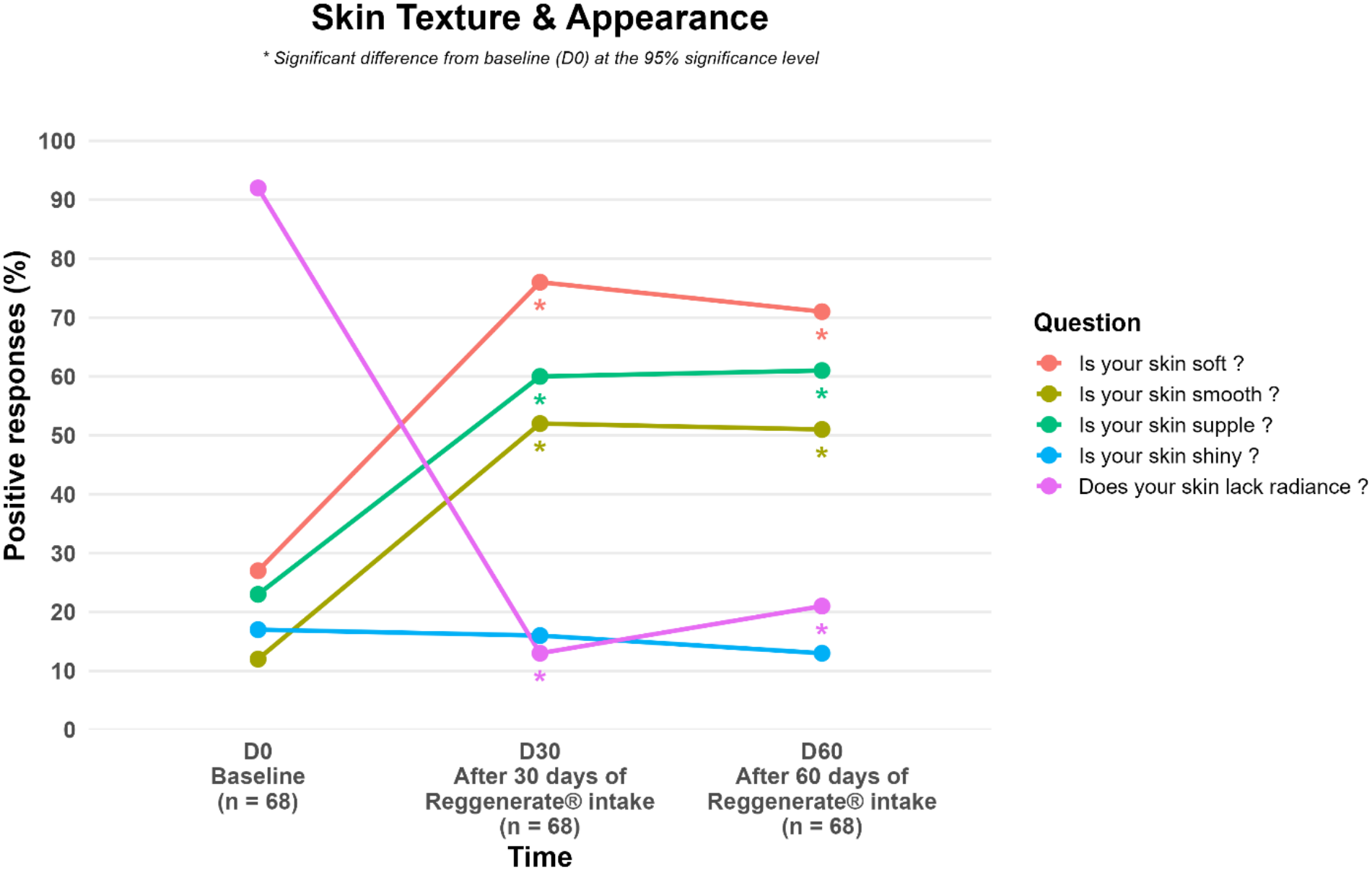
Changes in self-perceived skin texture and appearance during the 60-day Home Use Test (HUT). Participants’ responses regarding skin softness, smoothness, suppleness, shininess, and lack of radiance were assessed at baseline (D0), after 30 days (D30), and after 60 days (D60) of daily Reggenerate® supplementation. Results are expressed as percentages of participants agreeing with each statement. An asterisk (*) indicates a statistically significant difference compared with baseline (D0; p < 0.05).

##### 3.1.4.2. Firmness, elasticity and aging

Improvements were observed for parameters related to skin firmness, elasticity, and signs of aging. The proportion of participants agreeing that their skin lacked elasticity decreased from 90% at D0 to 9% at D30 and 19% at D60. Similarly, agreement that the skin lacked firmness decreased from 89% at D0 to 14% at D30 and 21% at D60. For the item “Is your skin prone to the first signs of aging?”, agreement decreased from 90% at D0 to 36% at D30 and 33% at D60. Finally, agreement that the skin was wrinkled decreased from 61% at D0 to 14% at D30 and 18% at D60.

For all four parameters, the differences compared with D0 were statistically significant at both D30 and D60 (p < 0.05). No significant difference was observed between D30 and D60.

**Figure 5.**
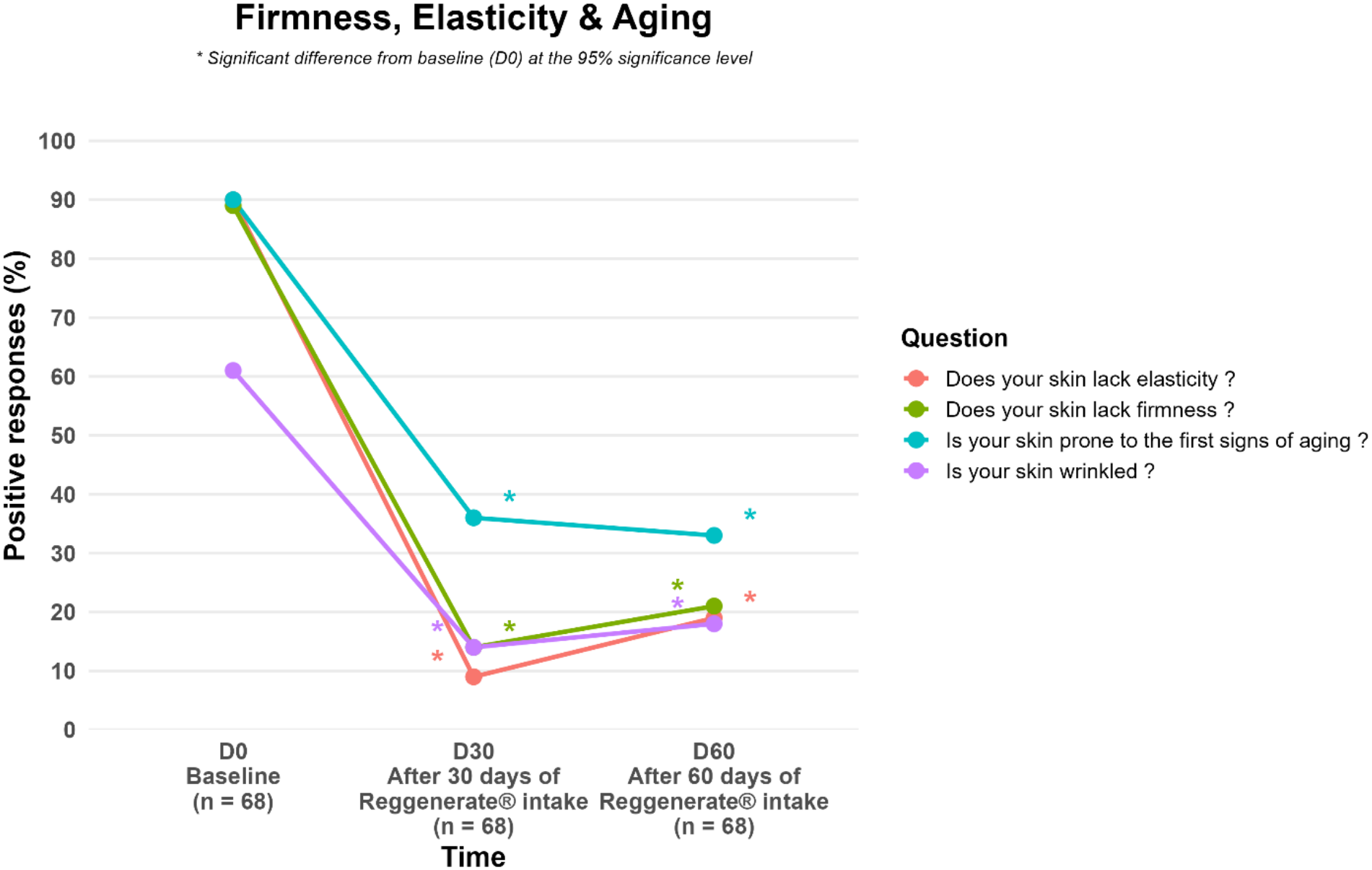
Changes in self-perceived skin firmness, elasticity, and signs of ageing during the 60-day Home Use Test (HUT). Participants’ responses regarding lack of skin elasticity, lack of firmness, the first signs of ageing, and wrinkles were assessed at baseline (D0), after 30 days (D30), and after 60 days (D60) of daily Reggenerate® supplementation. Results are expressed as percentages of participants agreeing with each statement. An asterisk (*) indicates a statistically significant difference compared with baseline (D0; p < 0.05).

##### 3.1.4.3. Hydration and skin barrier

Marked improvements were observed for parameters related to skin hydration and comfort. The proportion of positive responses to “Is your skin moisturized?” increased from 11% at D0 to 71% at D30 and 72% at D60. Conversely, agreement with “Does your skin feel tight?” decreased from 40% at D0 to 4% at D30 and 7% at D60. Similarly, agreement that the skin was dry or very dry decreased from 52% at D0 to 9% at D30 and 5% at D60.

These changes were statistically significant compared with D0 at both D30 and D60 (p < 0.05), with no significant difference between D30 and D60.

**Figure 6.**
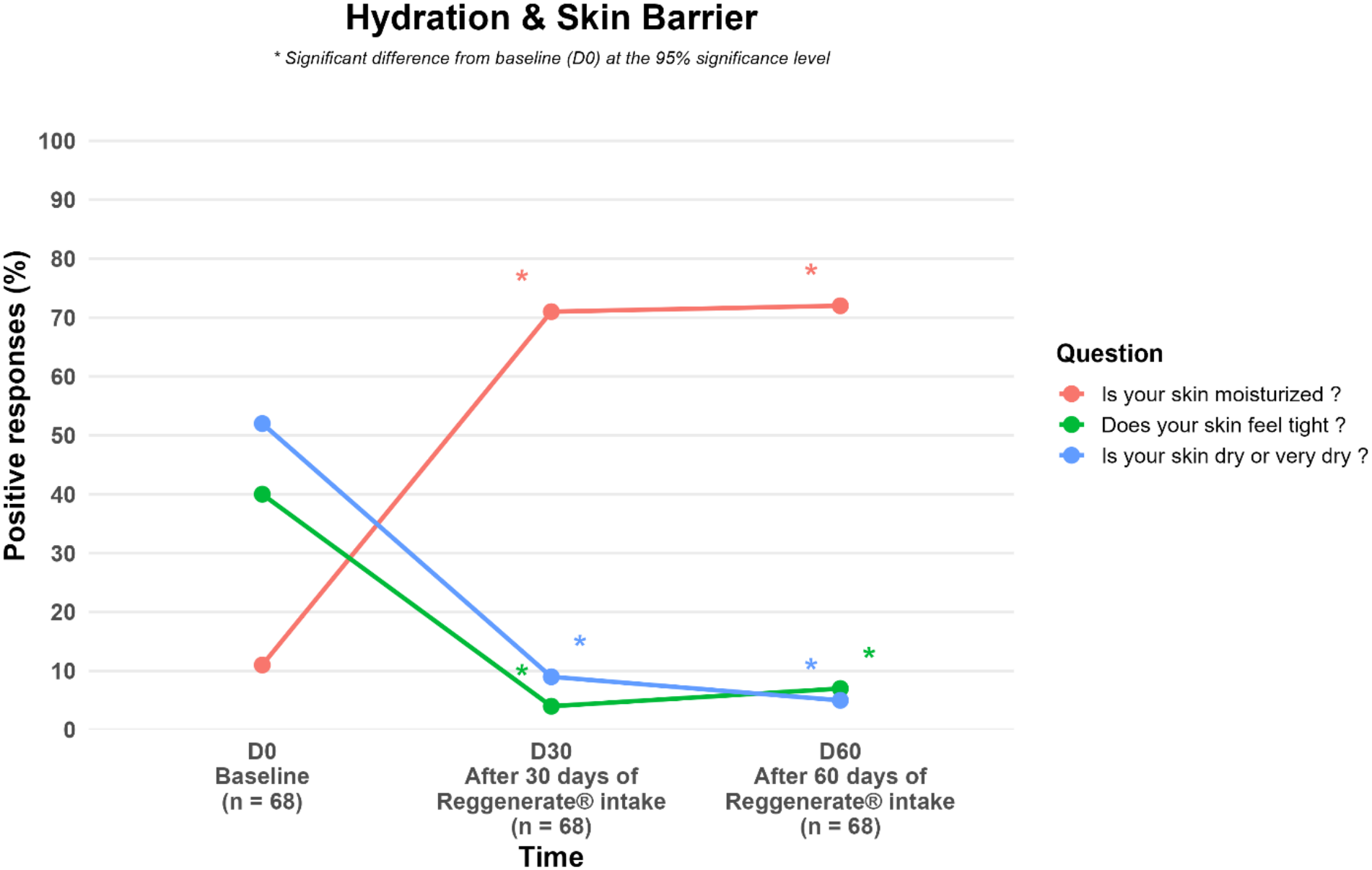
Changes in self-perceived skin hydration and barrier-related discomfort during the 60-day Home Use Test (HUT). Participants’ responses regarding skin moisturization, tightness, and dryness were assessed at baseline (D0), after 30 days (D30), and after 60 days (D60) of daily Reggenerate® supplementation. Results are expressed as percentages of participants agreeing with each statement. An asterisk (*) indicates a statistically significant difference compared with baseline (D0; p < 0.05).

##### 3.1.4.4. Skin imperfections and fatigue

Improvements were also observed for skin imperfections and signs of fatigue. The proportion of participants agreeing that their skin showed small spots decreased from 58% at D0 to 27% at D30 and 28% at D60. Similarly, agreement that the skin showed signs of tiredness decreased from 91% at D0 to 19% at D30 and 20% at D60. For both parameters, the differences compared with D0 were statistically significant at both D30 and D60 (p < 0.05), with no significant difference between D30 and D60.

For residual acne marks, agreement decreased from 11% at D0 to 2% at D30 and 4% at D60.

However, these changes were not statistically significant.

**Figure 7.**
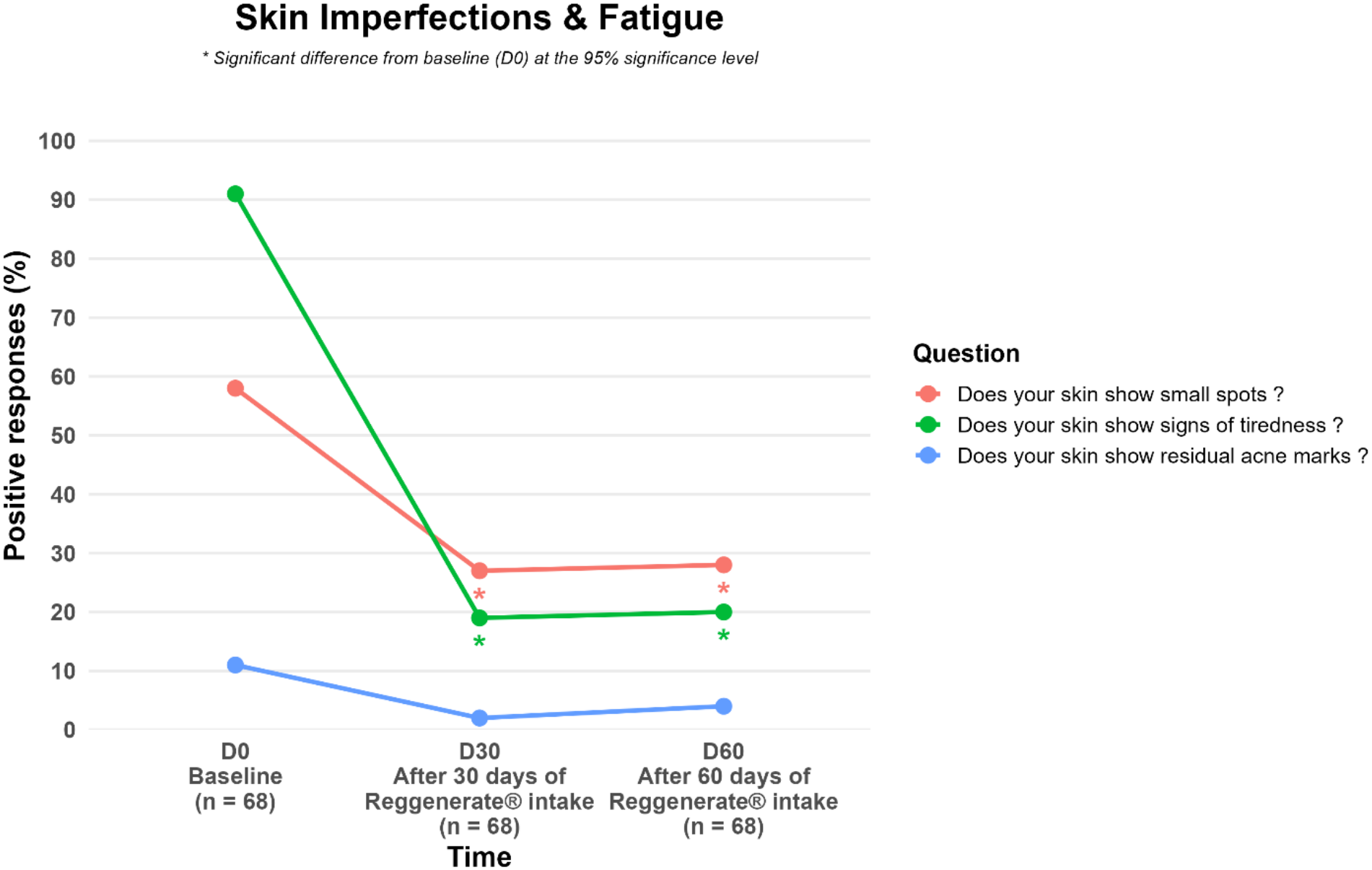
Changes in self-perceived skin imperfections and signs of fatigue during the 60-day Home Use Test (HUT). Participants’ responses regarding small spots, signs of tiredness, and residual acne marks were assessed at baseline (D0), after 30 days (D30), and after 60 days (D60) of daily Reggenerate® supplementation. Results are expressed as percentages of participants agreeing with each statement. An asterisk (*) indicates a statistically significant difference compared with baseline (D0; p < 0.05).

#### 3.1.5. Summary overview

The synthesis of results shows that daily oral supplementation with eggshell membrane powder for 60 days is associated with a positive perception of overall facial skin quality in this panel of women aged 40 to 70 years. Improvements were reported from D30 in overall skin quality, radiance, texture, firmness, elasticity, hydration, and skin comfort, and were generally maintained at D60.

Overall satisfaction was high, with 87% of participants reporting a positive perception after 1 month and 85% after 2 months. The perceived speed of action was also favorable, with 78% of participants reporting effects as early as D30. A reduction in overall facial skin discomfort was also observed, with the mean VAS score decreasing from 5.73/10 at baseline to 1.20/10 at D30 and 1.74/10 at D60.

The results from the individual skin-condition items further support these findings, with significant improvements compared with baseline for most parameters at both D30 and D60, while no significant differences were generally observed between D30 and D60. Overall, these results indicate a consistent positive perception of the product, with improvements across several dimensions of facial skin condition and a marked improvement in perceived skin comfort over the 60-day period.

### 3.2. Ex vivo study

#### 3.2.1. Cytotoxicity results

ESM was not cytotoxic at any concentration: explant viability was 113%, 97% and 99% of the untreated control at 0.05, 0.5 and 5 g/L, respectively. All three concentrations were therefore retained for gene expression analysis.

#### 3.2.2. Modulation of gene expression

Exposure of human skin explants to eggshell membrane (ESM) powder resulted in significant modulation of three genes involved in skin hydration, extracellular matrix homeostasis, and skin aging: HAS2, AQP1, and SIRT6 (Figure 1).

HAS2 expression was significantly reduced at 0.5 g/L (0.88-fold relative to the untreated aged control, p = 0.02), while a similar trend was observed at 0.05 g/L (0.78-fold). At 5 g/L, no significant modulation was observed. In contrast, AQP1 expression was significantly increased at 0.05 g/L (approximately 3.0-fold relative to the untreated aged control, p = 0.02), reaching a level comparable to that observed in the young reference explants. No significant effect was observed at 0.5 or 5 g/L. Similarly, SIRT6 expression was significantly increased at 0.05 g/L (1.7-fold relative to the untreated aged control, p = 0.04), with a level comparable to that of the young reference. No significant effect was observed at higher concentrations.

**Figure 8.**
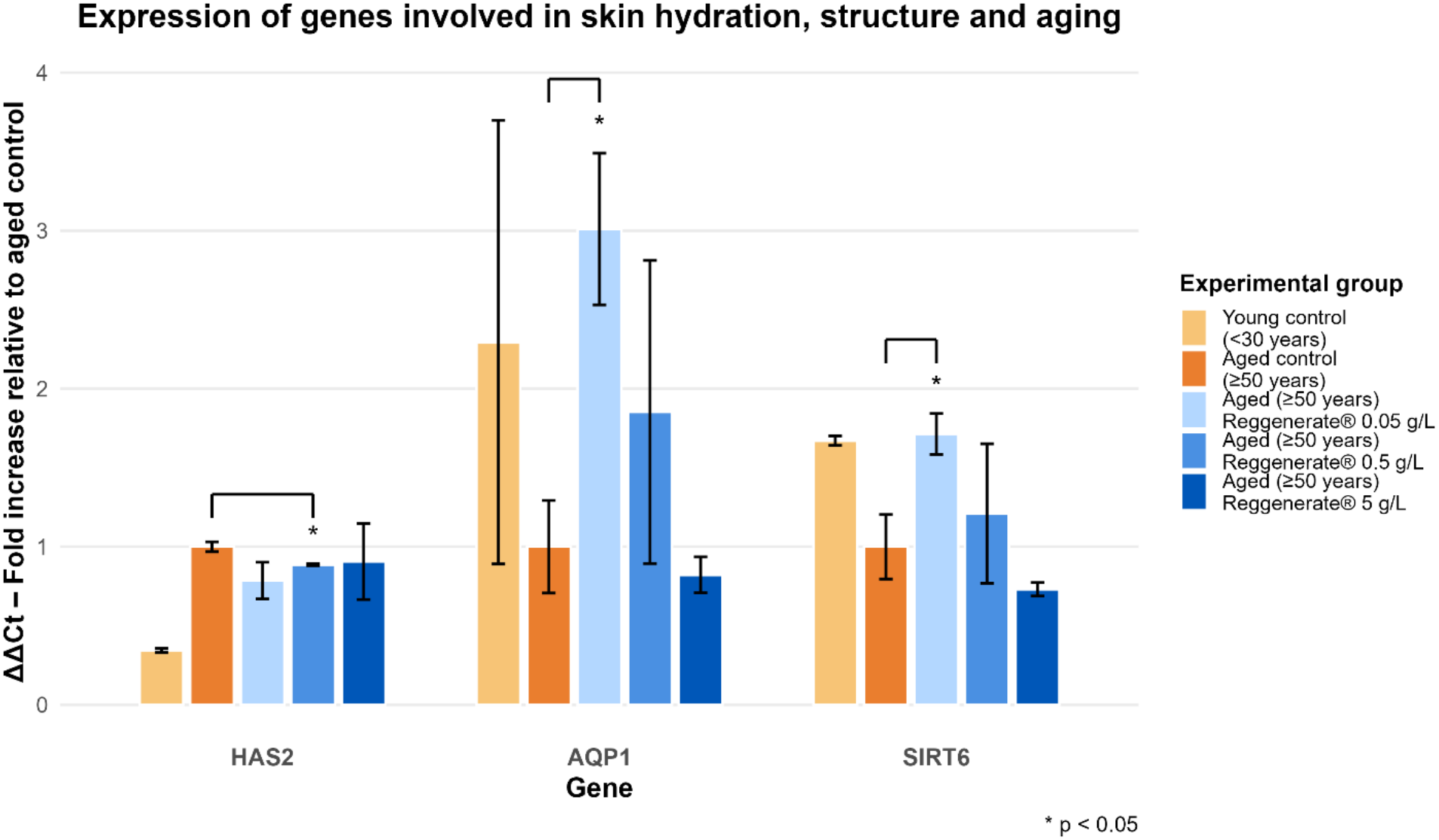
Effects of Reggenerate® on the expression of genes involved in skin hydration, structure, and ageing in human skin explants. Gene expression of HAS2, AQP1, and SIRT6 was assessed by RT-qPCR following 24-hour exposure to Reggenerate® at 0.05, 0.5, and 5 g/L. Untreated explants from a 55-year-old donor served as the aged control, while untreated explants from a 30-year-old donor served as the young control. Expression levels are presented as fold changes relative to the aged control, calculated using the ΔΔCt method. Data are expressed as mean ± SEM (n = 3 for the aged control and treated conditions; n = 2 for the young control). Asterisks (*) indicate statistically significant differences compared with the aged control (p < 0.05).

For the other genes analyzed, including COL1A1, COL3A1, COL4A1, FN1, HAS1, HAS3, MMP1, MMP3, TIMP1, AQP3, CD44, CDH1, CLDN1, TJP1, and IL10, no statistically significant modulation was observed. Overall, the results for these genes showed substantial variability between explants, limiting the interpretation of potential treatment-related effects. Further experiments with a larger number of biological replicates would therefore be required to confirm these observations and assess the reproducibility of these effects.

COL4A1 and HAS1 were not reliably quantified because of a non-specific melting curve and low expression levels (Ct > 30), respectively, and were therefore excluded from the analysis.

## 4. Discussion

This study combined a 60-day Home Use Test (HUT) with an exploratory *ex vivo* model using human skin explants to investigate the potential effects of eggshell membrane (ESM) supplementation on skin-related outcomes.

The HUT provides information based on participants’ self-perception under real-world conditions. Participants reported improvements in several aspects of facial skin condition, including overall skin quality, radiance, texture, firmness, elasticity and hydration. A marked reduction in perceived facial skin discomfort was also observed from D30 and was maintained at D60. These findings indicate a favorable self-perceived response during the study period. However, because the HUT was open-label and did not include a placebo or untreated control group, these results cannot establish that the observed changes were caused by ESM supplementation.

The *ex vivo* study first showed that ESM was not cytotoxic at the concentrations tested. Among the 18 genes analyzed, significant changes were observed for HAS2, AQP1 and SIRT6 under specific experimental conditions. At 0.05 g/L, AQP1 and SIRT6 expression were increased compared with the aged control, whereas HAS2 expression was reduced at 0.5 g/L. However, these findings should be interpreted with caution given the exploratory design, the small number of biological replicates and the variability observed between explants. In addition, no consistent pattern was observed across concentrations, and therefore no clear dose-response relationship can be established.

The *ex vivo* results therefore provide only preliminary indications that ESM exposure may affect the expression of a limited number of genes related to skin hydration and ageing. They do not demonstrate a biological or functional effect of ESM on skin, and the observed changes would need to be confirmed in experiments including a larger number of independent donors and biological replicates, together with functional measurements.

Overall, the two approaches provide complementary but independent observations. The HUT indicates a favorable perception of skin changes among participants, while the *ex vivo* findings are exploratory and require confirmation. Further controlled studies are therefore needed to determine whether ESM supplementation has measurable effects on skin and to investigate the mechanisms that may underlie these effects.

## 5. Limitations

Several limitations should be considered when interpreting the results. First, the HUT was an open-label study without a placebo or untreated control group, and efficacy outcomes were based on participants’ self-assessments. The observed changes may therefore be influenced by placebo effects, expectations or other uncontrolled factors.

The *ex vivo* study was also exploratory. Only two donors were included, with three biological replicates for the older donor and two for the younger donor after exclusion of one explant. The limited number of donors and explants, together with the variability observed for several genes, considerably limits the statistical power and generalizability of the findings. In addition, gene expression was assessed after a single 24-hour exposure and was not complemented by protein-level or functional measurements. The observed changes in AQP1, SIRT6 and HAS2 should therefore be considered preliminary and require replication before any biological interpretation can be established.

Furthermore, the *ex vivo* experimental conditions cannot be directly related to the oral supplementation used in the HUT. The concentrations tested in the culture medium do not correspond to a defined skin exposure following ingestion of 300 mg/day. The model also does not reproduce digestion, intestinal absorption, metabolism or systemic distribution of ESM-derived compounds.

## 6. Conclusion and perspective

The combination of an exploratory *ex vivo* model using human skin explants and a consumer study under real-world conditions provides complementary information on the potential of eggshell membrane (ESM) for skin health. The *ex vivo* study identified changes in the expression of a limited number of genes related to skin hydration and ageing under specific experimental conditions, while the consumer study showed that a significant proportion of participants perceived improvements in skin hydration, firmness, elasticity, radiance and overall skin comfort after two months of supplementation.

These findings remain preliminary, particularly for the *ex vivo* study, and do not establish a direct mechanism of action or clinical efficacy. Nevertheless, they support further investigation of ESM as an ingredient for skin health.

Future studies should include replicated *ex vivo* experiments with a larger number of independent donors, together with protein-level and functional analyses, to confirm the observed gene-expression changes. Randomized, placebo-controlled clinical trials incorporating objective instrumental measurements will also be needed to confirm the perceived benefits observed in the HUT. Finally, studies investigating the bioavailability and metabolism of ESM-derived compounds could help determine whether and how oral supplementation may influence skin biology.

## Author Contributions

M.M.: Writing – original draft. T.L.: Writing – review & editing. G.C.: Investigation, Formal analysis, Writing – review & editing. V.C.: Investigation, Writing – review & editing. M.d.L.: Investigation, Writing – review & editing. S.O.: Conceptualization, Project administration. X.L.: Supervision, Project administration, Writing – review & editing.

## Funding

This study was entirely funded by Circul’Egg.

## Acknowledgements

The authors would like to thank the teams at Ambiotis SAS and Silliker SAS – Mérieux NutriSciences for their contribution to the studies.

## Conflict of Interest

X.L. is an employee of Circul’Egg. M.M. is an intern at Circul’Egg. S.O. is the director of Circul’Egg.

T.L. is an intern at Circul’Egg. G.C. is an employee of Ambiotis SAS, while V.C. and M.d.L. are employees of Silliker SAS – Mérieux NutriSciences.

## Notes

### Competing Interest Statement

This study was entirely funded by Circul'Egg, the company that develops and commercializes Reggenerate. X.L. is an employee of Circul'Egg. M.M. and T.L. are interns at Circul'Egg. S.O. is a director of Circul'Egg. G.C. is an employee of Ambiotis SAS, while V.C. and M.d.L. are employees of Silliker SAS - Merieux NutriSciences.

## References

1. Lee H, Hong Y, Kim M (2021) Structural and Functional Changes and Possible Molecular Mechanisms in Aged Skin. IJMS 22:12489. 10.3390/ijms222212489

2. Feng C, Chen X, Yin X, et al (2024) Matrix Metalloproteinases on Skin Photoaging. J of Cosmetic Dermatology 23:3847–3862. 10.1111/jocd.16558

3. Shan L, Wang F, Zhai D, et al (2023) Matrix metalloproteinases induce extracellular matrix degradation through various pathways to alleviate hepatic fibrosis. Biomedicine & Pharmacotherapy 161:114472. 10.1016/j.biopha.2023.114472

4. Shin J-W, Kwon S-H, Choi J-Y, et al (2019) Molecular Mechanisms of Dermal Aging and Antiaging Approaches. IJMS 20:2126. 10.3390/ijms20092126

5. Papakonstantinou E, Roth M, Karakiulakis G (2012) Hyaluronic acid: A key molecule in skin aging. Dermato-Endocrinology 4:253–258. 10.4161/derm.21923

6. Itano N, Kimata K (2002) Mammalian Hyaluronan Synthases. IUBMB Life 54:195–199. 10.1080/15216540214929

7. Hara-Chikuma M, Verkman AS (2008) Roles of Aquaporin-3 in the Epidermis. Journal of Investigative Dermatology 128:2145–2151. 10.1038/jid.2008.70

8. Karimi N, Ahmadi V (2024) Aquaporin Channels in Skin Physiology and Aging Pathophysiology: Investigating Their Role in Skin Function and the Hallmarks of Aging. Biology 13:862. 10.3390/biology13110862

9. Rittie L (2002) UV-light-induced signal cascades and skin aging. Ageing Research Reviews 1:705–720. 10.1016/S1568-1637(02)00024-7

10. Quan T, Fisher GJ (2015) Role of Age-Associated Alterations of the Dermal Extracellular Matrix Microenvironment in Human Skin Aging: A Mini-Review. Gerontology 61:427–434. 10.1159/000371708

11. Vuong TT, Rønning SB, Ahmed TAE, et al (2018) Processed eggshell membrane powder regulates cellular functions and increase MMP-activity important in early wound healing processes. PLoS ONE 13:e0201975. 10.1371/journal.pone.0201975

12. Furukawa K, Kono M, Kataoka T, et al (2021) Effects of Eggshell Membrane on Keratinocyte Differentiation and Skin Aging In Vitro and In Vivo. Nutrients 13:2144. 10.3390/nu13072144

13. Park M, Won K, Lee J-H, et al (2025) Effects of Oral supplementation with eggshell membrane (Ovoderm®-AS) on skin health: A randomized, double-blind, placebo-controlled trial. Journal of Functional Foods 127:106713. 10.1016/j.jff.2025.106713

14. Ohto-Fujita E, Shimizu M, Sano S, et al (2019) Solubilized eggshell membrane supplies a type III collagen-rich elastic dermal papilla. Cell Tissue Res 376:123–135. 10.1007/s00441-018-2954-3

15. Ohto-Fujita E, Konno T, Shimizu M, et al (2011) Hydrolyzed eggshell membrane immobilized on phosphorylcholine polymer supplies extracellular matrix environment for human dermal fibroblasts. Cell Tissue Res 345:177–190. 10.1007/s00441-011-1172-z

16. Matsuoka R, Kurihara H, Yukawa H, Sasahara R (2019) Eggshell membrane protein can be absorbed and utilised in the bodies of rats. BMC Res Notes 12:258. 10.1186/s13104-019-4306-0

17. Kalman DS, Hewlings S (2020) The effect of oral hydrolyzed eggshell membrane on the appearance of hair, skin, and nails in healthy middle-aged adults: A randomized double-blind placebo-controlled clinical trial. J of Cosmetic Dermatology 19:1463–1472. 10.1111/jocd.13275

18. EFSA Panel on Dietetic Products, Nutrition and Allergies (EFSA NDA Panel), Turck D, Bresson J, et al (2018) Safety of egg membrane hydrolysate as a novel food pursuant to Regulation (EU) 2015/2283. EFS2 16:. 10.2903/j.efsa.2018.5363

